# AlphaGenome-Predicted Cis-Regulatory Variance Is Lower in Haploinsufficient Genes

**DOI:** 10.64898/2026.12.08.772254

**Authors:** Markus Marandi, Philipp Rentzsch, Tuuli Lappalainen

## Abstract

Dosage sensitivity reflects the severity of downstream phenotypic effects resulting from changes in gene expression levels. It is therefore an important determinant of regulatory constraint that helps interpret variants in disease-associated genes. Here, we evaluated whether deep-learning models capture regulatory variance and the genomic features associated with dosage constraint at the gene level. We selected 315 known haploinsufficient genes as defined by ClinGen and a comparative background set of 333 genes, and used the deep-learning model AlphaGenome to predict the effects of observed single-nucleotide variants in a 20 kb window centred on each transcription start site. Based on population variant allele frequencies, we computed the predicted *cis*-regulatory genetic variance 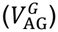 for each gene and compared it with previously calculated eQTL-derived 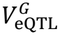 from GTEx as well as other established gene-level constraint metrics.

Across the 648 study genes, haploinsufficient genes carried lower predicted regulatory variance than background genes (median ratio 0.66 ×; two-sided *P*_MW_ = 1.36 × 10^−4^). 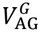 showed modest gene-level concordance with 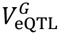 and established gene-level constraint metrics, but we detected no agreement with fine-mapped eQTL effect sizes at individual variants. The difference in the predicted variance between haploinsufficient and background genes was consistently captured across different variant frequencies and was strongest in the core promoter and downstream regions. These findings provide preliminary evidence that AlphaGenome-derived 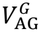 captures gene-level dosage sensitivity.

## 1 Introduction

Genetic variants that affect functional gene dosage are key drivers of human disease. Rare heterozygous loss-of-function variants and deletions that lead to loss of half of a gene’s dosage have been established as causes of many types of genetic disease, including neurodevelopmental, cardiovascular, and connective tissue disorders (Andersen et al. 2025; Collins et al. 2022). Beyond large-scale dosage changes, variants in regulatory DNA are major drivers of common, complex diseases (Maurano et al. 2012) by altering gene expression through promoters, enhancers, and other *cis*-regulatory elements (Wittkopp and Kalay 2012; Maurano et al. 2012).

Genes vary in their dosage sensitivity, meaning their ability to maintain normal downstream function despite changes in dosage. This is best characterised for haploinsufficient Mendelian disease genes, where loss of one copy, for example through a loss-of-function variant, leads to severe disease (Huang et al. 2010). Multiple metrics have been developed to classify genes in which depletion of loss-of-function variants indicates intolerance to such mutations, including LOEUF, pLI, RVIS, pHaplo, and pTriplo (Karczewski et al. 2020; Exome Aggregation Consortium et al. 2016;

Petrovski et al. 2013; Collins et al. 2022). Regulatory variants captured by eQTL studies are also depleted in dosage-sensitive genes, and aggregate *cis*-regulatory genetic variance calculated from empirical allele-specific expression or eQTL data 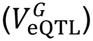 is correlated with many metrics of dosage sensitivity (Mohammadi et al. 2019). However, regulatory variant data sets are limited by statistical power of eQTL studies and by their poor ability to capture rare and highly context-specific regulatory variants, while linkage disequilibrium complicates nucleotide-level interpretation.

Sequence-to-function models that predict molecular readouts from DNA sequence have been introduced as a potentially powerful way to identify regulatory variants (Murphy et al. 2026). One prominent model is AlphaGenome, which uses a 1 Mb sequence context to predict RNA-seq coverage and other functional genomic tracks at high resolution (Avsec et al. 2026). Benchmarking has indicated both promise and limitations in the ability of sequence-to-function models to predict the effects of individual genetic variants (Avsec et al. 2026; Karollus et al. 2023); however, it is largely unknown how well such models capture dosage sensitivity and selective constraint affecting regulatory variation in human populations.

In this study, we used AlphaGenome’s variant scoring method to predict the transcript-level effects of variants observed in the human population for hundreds of genes (Google LLC 2025). The resulting predicted gene-level *cis*-regulatory variance 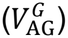 correlated with metrics derived from eQTL and population genetic data. Predicted regulatory variance was significantly lower in haploinsufficient genes, showing that AlphaGenome captures patterns of regulatory constraint in the genome.

## 2 Results

For each of 315 known haploinsufficient genes and 333 background genes, we scored all biallelic gnomAD v4.1 (Chen et al. 2024) single-nucleotide variants within a ±10 kb window of the TSS using AlphaGenome. This resulted in scoring 1,289,268 variants in the haploinsufficient genes and 1,308,193 variants in the background genes. The predicted expression effect was quantified as the natural-log fold change of ALT over REF mean coverage across the target gene’s annotated exons in skeletal muscle (Figure 1A; Methods).

**Figure 1.**
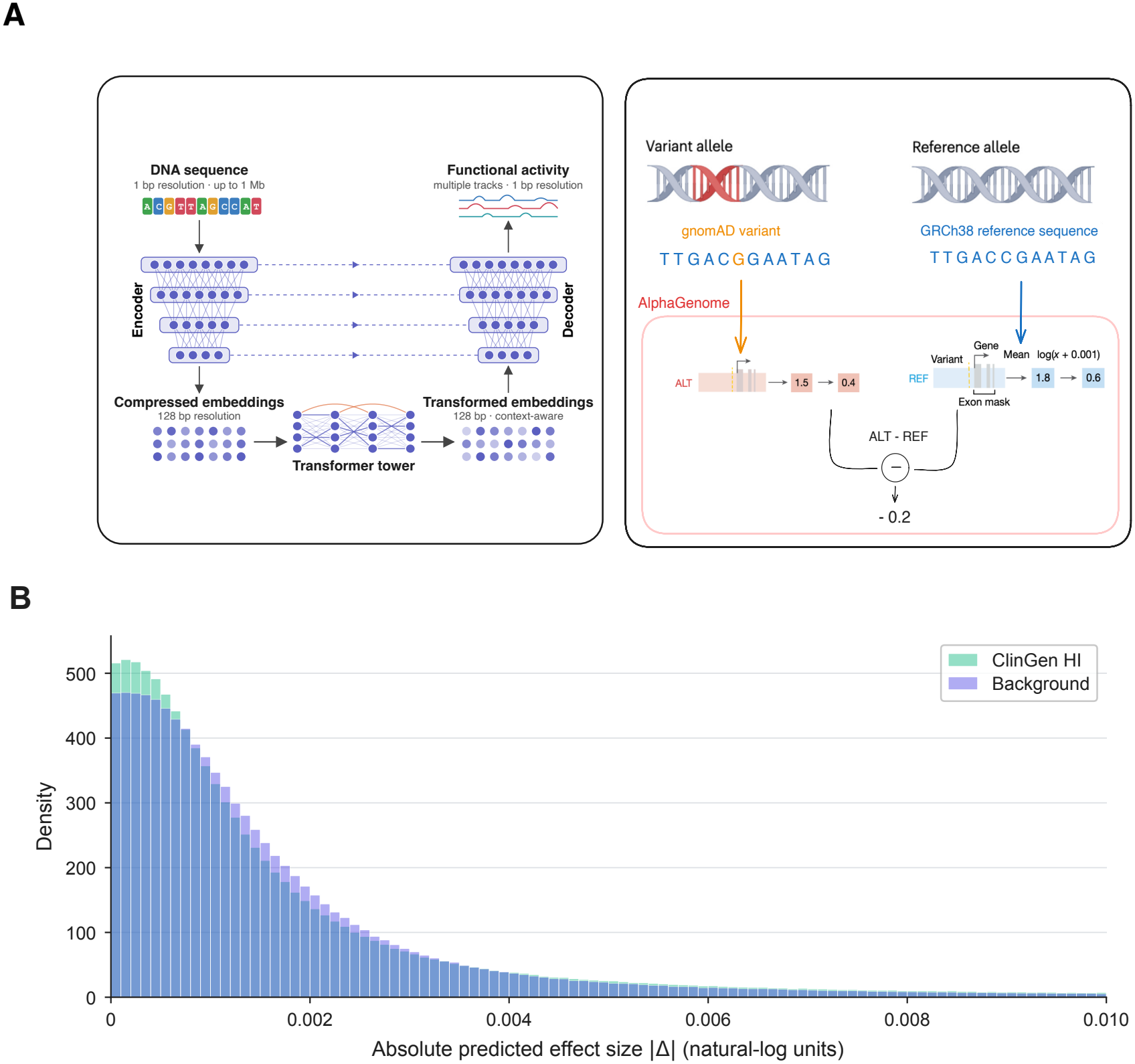
Scoring *cis*-regulatory variant effects in the study gene sets. (**A**) Adapted in part from Figure 1 of Murphy et al. (2026). Left: AlphaGenome processes a 1 Mb DNA sequence using a U-Net-style encoder–transformer–decoder architecture. Right: the reference and alternative alleles are scored with an exon mask to derive scores that predict the RNA-seq read-out of the target gene’s exons. The effect size is 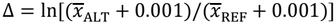 (**B**) Variant-level distribution of absolute effect sizes |Δ| for haploinsufficient and background genes on linear axes, in natural-log units. The displayed range [0,0.01] contains 93.7 % and 93.9 % of effects, respectively. Densities are normalized to each full cohort.

The absolute variant effect sizes were mostly small, with a minor proportion of larger effects (Figure 1B). Only 213 variants were also fine-mapped eQTLs in GTEx v10 skeletal muscle (McCreight et al. 2025). The Spearman correlation between AlphaGenome scores and fine-mapped allelic fold-change estimates (Mohammadi et al. 2017) for these variants was close to zero (*ρ =* 0.019, *P*_spearman_*=* 0.784). The matched set was small in part because significant eQTLs are rare in these genes: 248/315 (79 %) of haploinsufficient genes lacked a fine-mapped eQTL variant in skeletal muscle, compared with 184/333 (55 %) of background genes 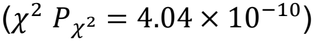.

Next, we evaluated whether aggregating observed variants by gene captures the overall variation in expression dosage. We calculated predicted gene expression variance 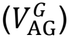 from AlphaGenome effect sizes and population allele frequencies (Methods), and observed that it was correlated with cross-tissue GTEx v7 eQTL-derived 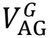 (Mohammadi et al. 2019; Rentzsch et al. 2025) across both gene sets (Spearman *ρ =* 0.445, two-sided *P*_spearman_*=* 1.60 × 10^−31^, *n =* 621 genes; Figure 2A). *V*_AG_^*G*^ also correlated with eight established gene-level constraint metrics: LOEUF (Karczewski et al. 2020), pTriplo and pHaplo (Collins et al. 2022), pLI (Exome Aggregation Consortium et al. 2016), ncGERP (Davydov et al. 2010), the tissue-specificity index Tau (Yanai et al. 2005), RVIS (Petrovski et al. 2013), and Episcore (Han et al. 2018) (Figure 2B). In all comparisons, the direction was consistent with greater constraint corresponding to lower predicted regulatory variance. Across the eight external metrics, the absolute correlation with 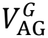 was larger than that with the allele-frequency-weighted mean absolute effect or the fraction of variants with |Δ| > 0.5, suggesting that 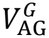 captures regulatory variance better than these simpler metrics.

**Figure 2.**
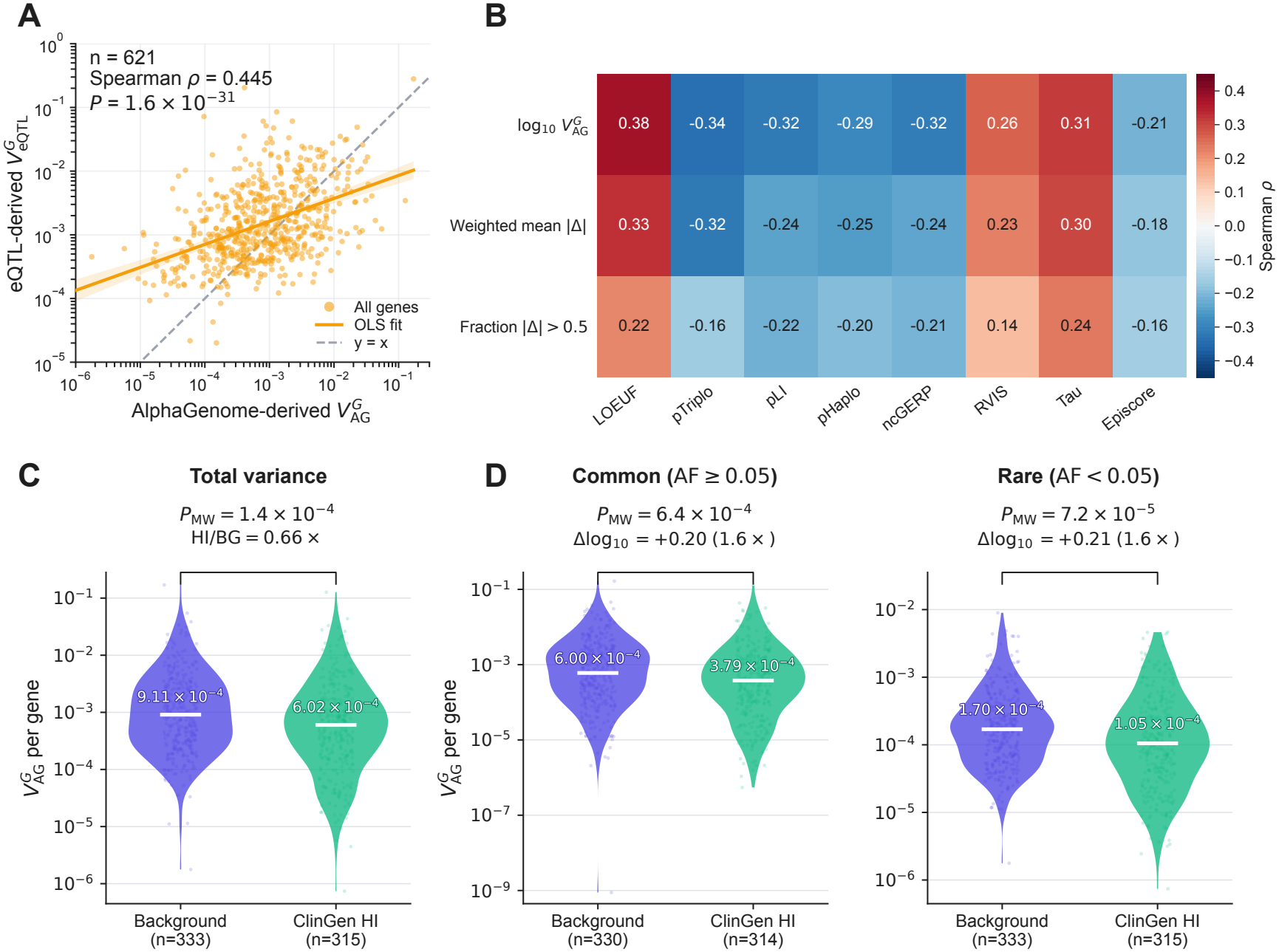
Predicted expression variance compared with other metrics and between gene sets. (**A**) Gene-level 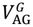 compared with cross-tissue GTEx v7 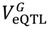 (Methods). (**B**) Spearman correlations of 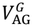, the allele-frequency-weighted mean absolute effect, and the fraction of variants with |Δ| > 0.5 with eight constraint metrics. (**C**) Total 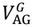 per gene in haploinsufficient and background genes, combining common and rare variants. Each point represents one gene; point opacity is 0.2, matching panel D. White lines and numbers mark medians. (**D**) Total 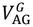 split into common (AF ≥ 0.05) and rare (AF < 0.05) variants. The brackets report HI/BG in C and background-minus-HI Δlog_10_ (with fold difference) in D. Four genes with zero common-variant 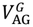 are omitted from the common-variant plot on the logarithmic axis but included in its Mann–Whitney test.

Haploinsufficient genes had lower total predicted regulatory variance than background genes (median 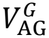 6.02 × 10^−4^ vs. 9.11 × 10^−4^; two-sided Mann–Whitney *P*_MW_*=* 1.36 × 10^−4^; Figure 2C), an effect not seen for 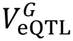 (1.28 × 10^−3^ versus 1.13 × 10^−3^; two-sided Mann–Whitney *P*_MW_*=* 0.51). The effect was seen in both common (AF ≥ 0.05) and rare (AF < 0.05) variant sets (two-sided Mann–Whitney; common: *P*_MW_*=* 6.44 × 10^−4^; rare: *P*_MW_*=* 7.20 × 10^−5^; Figure 2D). The depletion of predicted variance in haploinsufficient genes remained after adjusting for variant count by averaging 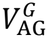 over 200 random subsets of 500 variants per gene (314 haploinsufficient and 330 background genes; two-sided Mann–Whitney *P*_MW_*=* 8.73 × 10^−5^). These results indicate that AlphaGenome effect-size predictions capture the depletion of regulatory variation in constrained genes.

### 2.1 Regional Distribution of Predicted Regulatory Variance

Next, we evaluated patterns of predicted regulatory variance across the window relative to the TSS. We divided the 20 kb window into five regions: distal upstream [−10 kb, −2 kb), proximal upstream [−2 kb, −200 bp), core promoter [−200 bp, +200 bp), proximal downstream [+200 bp, +2 kb), and distal downstream [+2 kb, +10 kb) (Figure 3A). The regional analysis included all 315 haploinsufficient and 333 background genes.

**Figure 3.**
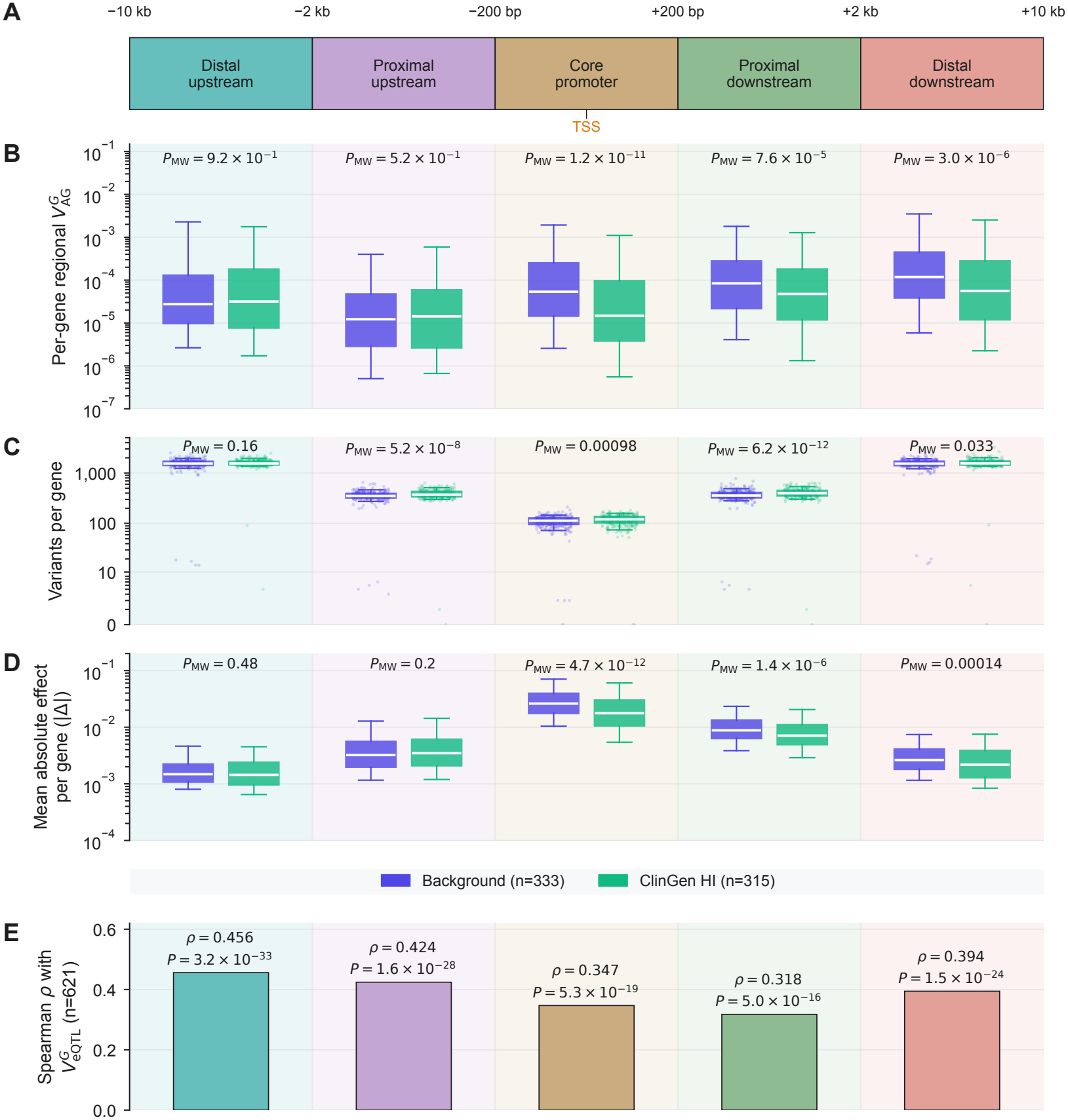
Regional distribution of predicted 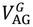 relative to the TSS. (**A**) Assignment of variants to five non-overlapping regions relative to the TSS; region widths are not drawn to genomic scale. (**B**) Per-gene regional 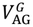 . Labels give two-sided Mann–Whitney *P*_MW_. (**C**) Variant counts per gene in each region, with two-sided Mann–Whitney *P*_MW_. The vertical axis shows *n* + 1 on a logarithmic scale so genes with zero variants remain visible. (**D**) Per-gene arithmetic mean of absolute predicted effect sizes |Δ| in each region, with two-sided Mann–Whitney *P*_MW_. Genes with no variants in a region are omitted from that region. (**E**) Spearman correlations between regional 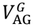 and cross-tissue GTEx v7 gene-level 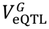 in the same 621 genes as Figure 2A; bars show Spearman *ρ* and labels give *ρ* and two-sided, unadjusted *P* values. In panels B–D, boxes show the interquartile range, white lines the median, and whiskers the 5th–95th percentiles. Panels B and C include all 333 background and 315 haploinsufficient genes.

Across all 648 genes, the distal-downstream region contained the largest share of regional 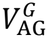 (38 %), followed by the proximal-downstream region (19 %), distal-upstream region (18 %), core promoter (17 %), and proximal-upstream region (8 %). AlphaGenome prediction quality is also likely to vary across the regions, and thus these proportions do not have a direct biological interpretation, but it is noteworthy that much of the variance predicted by AlphaGenome was derived from the core promoter region of only 400 bp in length. Mean absolute predicted effect size was largest in the core promoter and decreased with distance from the TSS (Figure 3D).

On average, haploinsufficient genes had lower regional 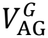 than background genes in the core promoter (*P*_MW_*=* 1.15 × 10^−11^; Figure 3B) and to a lower extent in both downstream regions (*P*_MW_*=* 7.56 × 10^−5^ for proximal downstream, *P*_MW_*=* 3.01 × 10^−6^ for distal downstream), with no significant difference detected between the gene classes in the upstream regions. While this may reflect stronger biological constraint in the core promoter and in the gene body, the underlying nature of this pattern remains unclear as it could also have been caused by AlphaGenome not accurately predicting enhancer effects.

Variant counts differed between the gene classes, but the median count per gene was higher in haploinsufficient genes in every region but the distal upstream region (Figure 3C). Thus, the lower promoter and downstream 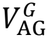 in haploinsufficient genes cannot be attributed simply to fewer variants per gene, and is linked to lower mean absolute predicted effect sizes (Figure 3D).

Comparing regional 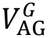 with the gene-level 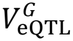, all five regions correlated significantly (Figure 2A; Figure 3E). The highest correlations were observed in the distal upstream (*ρ =* 0.456, *P =* 3.22 × 10^−33^) and proximal upstream regions (*ρ =* 0.424, *P =* 1.61 × 10^−28^), with slightly weaker correlations observed for distal downstream (*ρ =* 0.394, *P =* 1.52 × 10^−24^), core promoter (*ρ =* 0.347, *P =* 5.32 × 10^−19^), and proximal downstream (*ρ =* 0.318, *P =* 5.01 × 10^−16^). As none of the regional correlations was clearly higher than the correlation with total 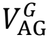, these comparisons do not attribute gene-level 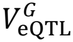 to individual regions.

## 3 Discussion

Predictive models of variant effects have emerged as a promising tool for investigation of genetic regulatory architecture of the human genome. This may be particularly important for patterns that are difficult to capture in eQTL studies, such as causal variants, rare variants and developmental contexts in which eQTL studies are underpowered. Furthermore, predictive models potentially enable investigation at nucleotide resolution in a broad genomic context beyond currently available experimental methods.

Here, we investigated AlphaGenome’s ability to capture the regulatory variance of genes by adapting the ANEVA concept of genetic variance in gene expression *V*^*G*^ to AlphaGenome *in silico* variant-effect predictions (Mohammadi et al. 2019). Although benchmarking data at the single-variant level were sparse, gene-level 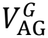 correlated with 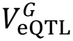 and established constraint metrics. The predicted variance was lower in haploinsufficient genes than in background genes, indicating that AlphaGenome captures patterns of selective constraint on regulatory variants in dosage-sensitive genes.

The difference in predicted variance between haploinsufficient and background genes was largely derived from variants in the core promoter and gene body regions downstream from the TSS, likely caused by smaller absolute variant effect sizes in the haploinsufficient genes. In contrast, predicted variance of all five regions correlated with 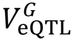 to a similar magnitude as total 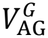 . However, AlphaGenome’s ability to predict variant effects is likely to vary between the promoter, enhancers and variants in the gene body, which limits the biological patterns that can be inferred from the observed results.

Benchmarking predictive models is a longstanding challenge because a true gold standard often does not exist. In this work, the metrics of selective constraint and the classification of haploinsufficient and background genes were derived from diverse empirical data sets, each with its own biases and limitations. Furthermore, our analysis did not attempt to control for differences in GC content, expression level, or gene length because some of these may reflect biological patterns of interest rather than confounders. We used only AlphaGenome, and further research is needed to determine which results generalise to other predictive models. Model uncertainty was not estimated, and defining meaningful confidence intervals for predicted 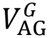 values would be challenging. Due to practical constraints, we analysed only a subset of genes and one cell-type context. The gene-level eQTL reference is a cross-tissue summary based on each gene’s lead eQTL, whereas the predictions used a skeletal-muscle context, which may weaken the observed concordance. The 20 kb window also restricts the analysis to variants in the proximal cis-regulatory window rather than the complete cis-regulatory region of each gene.

Despite these limitations, our results point to promising avenues for future research. The architecture of genetic variation in human populations results from population-genetic processes operating over long periods and leaving their imprint in the genome. AlphaGenome appears able to capture some of these patterns without being explicitly trained on population-genetic data. These tools may therefore support gene-level investigation of dosage-sensitive genes and improve our understanding not only of the molecular processes of gene regulation, but also of how gene regulation is constrained by selection.

## 4 Methods

The analyses were implemented as a Nextflow pipeline of Python scripts and executed in an HPC environment. All pipeline code and downstream analyses are publicly available (Marandi 2026a, 2026b).

### 4.1 Gene Set Selection

Dosage-sensitivity data were downloaded from the ClinGen File Downloads portal (https://search.clinicalgenome.org/kb/downloads; accessed 10 January 2026) (Andersen et al. 2025; Riggs et al. 2020). Haploinsufficient genes were selected by requiring the highest-confidence tier (“sufficient evidence”) for haploinsufficiency.

A background set of 349 genes was selected randomly from the 12,581 genes that were not in the haploinsufficient set, had a median skeletal-muscle expression above 1 TPM and an expression above 0.1 TPM in at least 20 % of tissues in GTEx v10 (The GTEx Consortium 2022). The gene sets were not matched on expression: median skeletal-muscle expression was 4.5 TPM in haploinsufficient and 9.2 TPM in background genes (two-sided Mann–Whitney *P =* 2.9 × 10^−10^), and 96 haploinsufficient genes had a median below 1 TPM.

In total, variants were scored for 316 haploinsufficient and 349 background genes. 17 genes (16 background and one haploinsufficient) were later excluded due to a mismatch between the originally annotated TSS and the canonical TSS, defined by MANE Select (including 15 background genes that do not have a MANE Select transcript). The final sets comprised 315 haploinsufficient and 333 background genes. All 648 genes have a MANE Select (v1.4, GRCh38) transcript (Morales et al. 2022), and 331 of the 333 background genes are protein coding, as are all haploinsufficient genes.

### 4.2 Variant Data

For each gene, we defined a 20 kb window centred on the TSS (±10 kb; MANE Select v1.4 coordinates, GRCh38) and selected all variants in gnomAD v4.1 (Chen et al. 2024). This interval defines which variants enter the analysis; it does not define the sequence context used by AlphaGenome during scoring, which is 1 Mb centred on the variant position. No allele-count or allele-frequency threshold was applied. Records with allele count zero were retained but contributed zero to 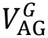 because their allele frequency is zero. Allele frequency, allele count, and total allele number were retained from gnomAD.

### 4.3 AlphaGenome Variant Scoring

Following the RNA-seq variant-scoring strategy described by Avsec et al. (2026), all variants were scored using AlphaGenome’s 1 Mb model and *GeneMaskLFCScorer* through the Python API (Google LLC 2025), for the skeletal-muscle polyA+ RNA-seq track. For each variant, the model was run on the reference and alternative sequences across the 1 Mb input window; an exon mask restricted the signal to annotated exonic bins. Coverage was averaged over all exon-overlapping output bins of the target gene. The variant effect was defined as

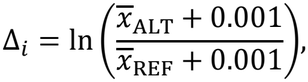

where 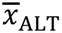 and 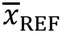 are the mean predicted coverages for the alternative and reference sequences.

### 4.4 Quantification of Gene-Level 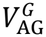

Following the ANEVA formulation (Mohammadi et al. 2019), predicted gene-level genetic variance was calculated as

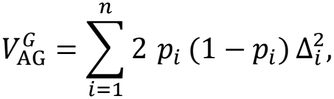

where *p*_*i*_ is the gnomAD allele frequency of variant *i*.

To assess the contribution of different variant groups, variants within each gene were grouped and 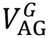 was calculated separately for each group. It was decomposed by allele frequency (common, AF ≥ 0.05; rare, AF < 0.05; and by raw allele-count bins) and by five non-overlapping, left-closed and right-open intervals relative to the TSS: distal upstream [−10 kb, −2 kb), proximal upstream [−2 kb, −200 bp), core promoter [−200 bp, +200 bp), proximal downstream [+200 bp, +2 kb), and distal downstream [+2 kb, +10 kb).

### 4.5 eQTL Concordance

Gene-level 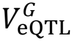 estimates were taken from the gene-metric table compiled by Rentzsch et al. (2025), which reused the GTEx v7 estimates of Mohammadi et al. (2019). In each tissue, 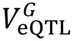 was calculated from the allelic fold change (Mohammadi et al. 2017) and allele frequency of the gene’s lead eQTL, and the tissue estimates were combined into one cross-tissue value per gene as an expression-weighted harmonic mean. For the variant-level comparison, AlphaGenome scores were matched by chromosome, position, and allele pair to variants in GTEx v10 skeletal-muscle SuSiE credible sets (McCreight et al. 2025), and compared with fine-mapped allelic fold-change estimates (Mohammadi et al. 2017).

## 5 Data and Code Availability

The variant-generation and scoring pipeline, and the downstream analysis code used to produce all figures and statistics in this manuscript, are publicly available (Marandi 2026a, 2026b). Population variant data are from gnomAD v4.1 (Chen et al. 2024). GTEx v10 median expression was used for gene filtering (The GTEx Consortium 2022); GTEx v10 skeletal-muscle SuSiE credible sets were used for variant-level concordance (McCreight et al. 2025); and gene-level 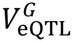 estimates were taken from the cross-tissue GTEx v7-derived values of Mohammadi et al. (2019), as compiled by Rentzsch et al. (2025). ClinGen Dosage Sensitivity Map data are publicly available (Andersen et al. 2025). AlphaGenome predictions were generated via the model release described in Avsec et al. (2026).

## Acknowledgements

We thank the whole Lappalainen Lab for their support and scientific input throughout this project. Computational resources were provided by the National Academic Infrastructure for Science and Information Systems (NAISS) at the PDC Center for High Performance Computing, KTH Royal Institute of Technology (NAISS 2024/6-322), and at the National Supercomputer Centre (NSC), Linköping University (Berzelius-2025-176). This work was supported by a Wallenberg Scholar award 2024 to T. Lappalainen (Knut and Alice Wallenberg Foundation, grant no. KAW 2023.0337) and by a Göran Gustafsson award 2023 to T. Lappalainen.

M.M. performed the analysis, developed the pipeline, and wrote the first version of the manuscript; P.R. and T.L. supervised the project and provided scientific input.

T.L. is an advisor and shareholder at Variant Bio. The other authors declare no competing interests.

